# Dissecting cellular remodeling and molecular responses in human immune aging with PRIMORA

**DOI:** 10.64898/2026.12.10.773106

**Authors:** Wanzhe Xu, Zhenhua Zhang, Jinyu Wu, Yizhou Zhuang, Yawen Zhang, Yuan Gao, Wenchao Gu, Xiucai Ye, Yitao Yang, Kenta Nakai

**Author notes:** These authors contributed equally: Wanzhe Xu, Zhenhua Zhang.

## Abstract

Single-cell atlases are a common reference for human immune aging, yet annotating new data directly, separating proportion shifts from continuous within-type changes, and linking gene changes to aging states remain difficult. These limitations share one cause: atlas cells are observed and labeled rather than placed in a unified, interpretable, and editable representation. To address this, we present PRIMORA, a foundation model atlas pretrained on 30.8 million human blood cells that aligns gene expression with natural language while keeping it editable. Using this representation, PRIMORA annotates new data without reintegration, separates compositional shifts from continuous state drift, and perturbs genes to yield interpretable molecular responses. Applying this framework across the human lifespan reveals that naive CD4 T cells remain stable in abundance yet drift as one population toward memory states. Furthermore, module exchange links this drift to continuum genes including TSHZ2 and AFF3, whereas effector T-cell shifts center on cytotoxic programs. PRIMORA enables immune assessment across cohorts and interventions and prioritizes candidate aging genes.

## Introduction

Single-cell transcriptomics makes it possible to catalogue circulating immune cells at single-cell resolution, and large-scale peripheral blood atlases are building references in this way across diverse human populations.^1–4^ Across the human lifespan, single-cell studies spanning young adulthood to extreme longevity have charted broad reorganization of the peripheral immune system with age, including steep loss of naive CD8 T cells, accumulation of differentiated cytotoxic effector populations, and widespread transcriptional shifts linked to heightened infection risk, blunted vaccine responses, and chronic inflammation.^5–9^ Together, these studies have established a common cellular reference for research on human immune aging.

However, conventional atlases use discrete type labels defined by clustering and marker genes as the basic unit of knowledge, limiting both how they are used across cohorts and how age-related changes are interpreted. For new datasets to make use of an atlas, they typically must be reintegrated with the reference or paired with project-specific label-transfer models.^10–12^ Type labels also summarize what a cell is, yet struggle to express continuous molecular differences within the same type, entangling changes in cell proportions with changes in intrinsic cell state. Peripheral T cells illustrate this challenge: whereas naive CD8 T cells contract markedly with age alongside expansion of differentiated effector subsets,^13,14^ naive CD4 T cells remain largely stable in abundance yet accumulate extensive age-associated transcriptional differences.^1^ Whether cells bearing the same label undergo turnover of finer subgroups or a continuous shift in state remains difficult to resolve from discrete annotations alone.

The knowledge carried by an atlas is also mainly observational. Age-associated expression profiles and inferred regulatory networks^15^ record where genes change with age and which transcripts covary. Answering molecular questions, however, requires knowing how perturbing a gene or gene set in a defined immune context reshapes its identity readout or aging state. Obtaining such responses experimentally at atlas scale remains difficult, as genetic perturbation screens in primary human T cells read out mainly proliferation or individual cytokines, or cover limited gene sets under *in vitro* stimulation.^16,17^

Single-cell foundation models offer new possibilities for addressing this gap. Models pretrained on large transcriptomic corpora learn contextual relationships between genes and support *in silico* perturbation by modifying inputs; ^18–20^ in parallel, aligning expression with natural language attaches readable biological semantics to cell representations. ^21^ Yet these advances remain fragmented and unsuited for aging studies: rank-based inputs miss magnitude changes that preserve gene order, perturbations in expression-only models yield latent shifts without semantic readouts, and general purpose models do not organize knowledge around human blood cell types or aging states. Consequently, to investigate an immune aging question, researchers must still assemble cohorts, define cellular contexts, and perform large-scale inference themselves

Therefore, we propose a peripheral immune aging atlas centered on a foundation model and built PRIMORA. Pretrained across 30.8 million healthy human blood transcriptomes and paired expression–language descriptions from 19 cohorts, PRIMORA aligns cell representations with biological language while keeping gene expression editable, establishing a unified coordinate across the human lifespan. In this coordinate, the atlas is no longer only a static catalogue of cell types, but becomes a reference that can be annotated, interpreted, and perturbed. We show that PRIMORA annotates new cohorts without reintegration, reads out continuous functional states, and separates compositional shifts from intrinsic remodeling. Using this decomposition, we find that cell abundance and internal state change differently across lineages over the lifespan. Specifically, naive CD4 T cells remain stable in proportion yet drift as an undivided population along a naive-to-memory continuum, whereas CD8 T cells progress through ordered cytotoxic states. Building on this, systematic *in silico* perturbation adds a layer of interpretable molecular responses on top of the atlas, recovering lineage transcription factors without supervision. Moreover, young-versus-older module exchange shows that the naive CD4 T-cell shift links to continuum genes including *TSHZ2* and *AFF3*, whereas effector T-cell shifts center on cytotoxic and inflammatory programs.Across cytokine stimulation, seasonal influenza vaccination, single-cell surface protein profiling, and independent population cohorts, a unified workflow from direct mapping and state tracking to perturbation-based interpretation captures acute immune activation and age-related differentiation while preserving lineage identity.

## Results

### PRIMORA maps 19 cohorts into a shared immune aging atlas

We pretrained the dual-encoder foundation model PRIMORA on 30,825,975 healthy PBMCs and paired descriptions from 19 public cohorts (1,876 donors; 1,840 with exact ages from infancy to 100 years; Fig. 1a–e, Supplementary Fig. 1, Supplementary Table 1, and Methods). Each cell’s expression profilewas paired with text specifying cell identity and expression-derived state, excluding age, sex, and cohort from text and model inputs (Fig. 1a). At inference, the expression encoder alone maps single-cell transcriptomes to PRIMORA representations, enabling direct readout of 23 fine-grained immune identities, 18 functional program scores, and similarities to arbitrary text prompts. (Fig. 1d).

**Fig. 1.**
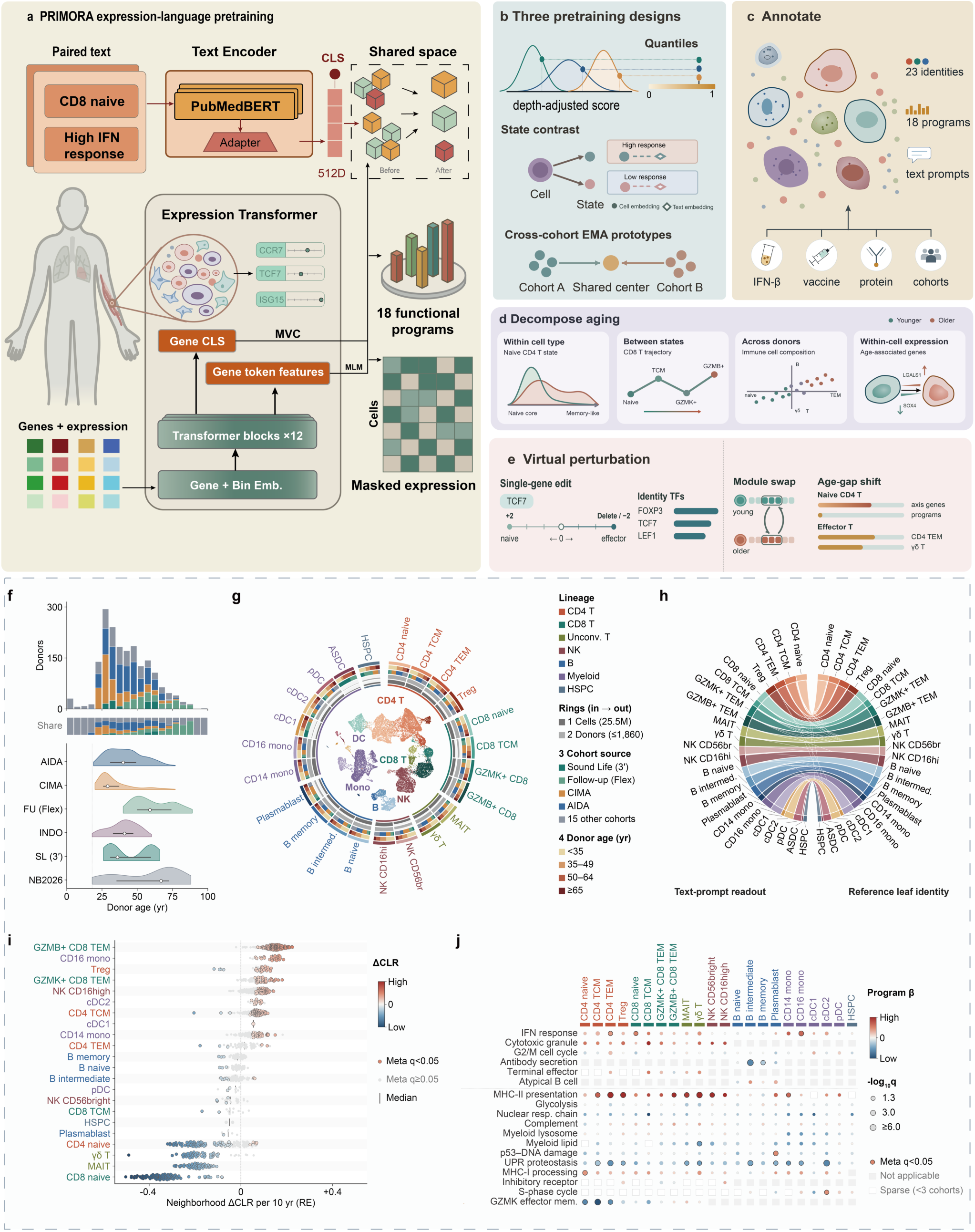
PRIMORA maps peripheral blood cells across 19 cohorts into a shared coordinate and resolves age-associated shifts. **a**, PRIMORA links gene-expression profiles to descriptions of cell identity and state across 30.8 million PBMCs from 1,876 donors in 19 cohorts. **b**, Functional state calibration, high–low state contrasts, and alignment of cell identities across cohorts. **c**, The frozen model assigns cell identities, scores 18 functional programs, and matches text prompts in stimulation, vaccination, proteomic, and independent cohort datasets. **d**, Four levels of immune aging are examined: naive CD4 T-cell state drift, CD8 T-cell differentiation, immune cell composition, and gene expression within cell types. **e**, In silico gene editing measures shifts along the naive–effector axis. Module exchange between younger and older donors estimates how much each gene set contributes to the age-associated difference. **f**, Donor ages and cohort composition for 1,840 donors with known age (top and middle). Dots and bars show the median and interquartile range for 1,468 adults across six cohorts (bottom). **g**, Atlas of 23 immune identities across 25,495,014 cells. The central UMAP shows 26,105 held-out cells from 92 donors. Rings show lineage, cell and donor counts, cohort composition, donor age, and identity, from inside out. **h**, Text-predicted identities (left) and reference labels (right) agree for 95.4% of 25,705 held-out cells from 92 donors. Chord width indicates cell count. **i**, Neighborhood abundance changes per decade (log₂ fold change) across 1,168 neighborhoods from 1,415 donors in six cohorts. Colored points indicate q < 0.05. Vertical ticks mark medians. **j**, Age associations for 18 programs across 22 identities. Color shows percentage-point change per decade, point size shows −log₁₀(q), and black outlines indicate q < 0.05. Gray squares denote inapplicable pairs and open squares indicate fewer than three evaluable cohorts.

In this representation space, homologous immune cells converged across cohorts without batch integration, encompassing 25,495,014 cells across 23 identities spanning CD4 T, CD8 T, unconventional T, natural killer (NK), B, myeloid, and hematopoietic stem/progenitor cells (HSPCs; Fig. 1f and Supplementary Fig. 1). On 25,705 cells from 92 held-out validation donors, zero-shot text-prompted readout matched reference labels at 95.4% (98.5% at lineage level; Fig. 1g and Supplementary Fig. 1). Across 24,000 held-out cells, PRIMORA outperformed seven representation and integration methods in clustering and biological conservation while matching Harmony in batch correction without batch labels (Supplementary Fig. 1 and Supplementary Table 2).^10,11^

Building on this unified representation, we partitioned the space into 1,500 Milo neighborhoods ^22^ across 1,415 baseline adults from six cohorts identified 616 age-associated neighborhoods among 1,168 single-identity neighborhoods (Fig. 1h): naive CD8 T, mucosal-associated invariant T (MAIT), and γδ T neighborhoods contracted, whereas GZMB^+^ CD8 effector-memory T (TEM), CD16 monocyte, and NK CD16high neighborhoods expanded.^5,13^ Concurrently, 30 of 284 evaluable program-by-identity pairs shifted with age (Fig. 1i and Supplementary Fig. 1): MHC-II presentation rose across eight identities, led by γδ T alongside CD4 TEM, GZMB^+^ CD8 TEM, regulatory T (Treg), MAIT, and NK CD56bright persisting in T cells after adjusting for donor monocyte share (Supplementary Fig. 1), while proteostasis declined across ten identities. Whereas neighborhoods moved uniformly within most identities, naive CD4 T cells split into contracting and expanding neighborhoods across neighborhood scales (Fig. 1h).

We pretrained the dual-encoder foundation model PRIMORA end-to-end on 30,825,975 healthy PBMCs and paired descriptions from 19 public cohorts. The text and expression encoders were aligned in a shared representation space (Fig. 1a). The text and expression encoders were aligned in a shared representation space. At inference, taking single-cell transcriptomes alone, the expression encoder outputs PRIMORA representations, enabling direct readout of 23 fine-grained immune identities, 18 functional program scores, and similarities to arbitrary text prompts, thereby supporting zero-shot annotation of new datasets, four-layer aging decomposition, and *in silico* perturbation (Fig. 1c–e).

In this representation space, homologous immune cells converged across cohorts without batch integration, encompassing 25,495,014 cells across 23 fine-grained identities spanning CD4 T, CD8 T, unconventional T, natural killer (NK), B, myeloid, and hematopoietic stem/progenitor cells (HSPCs; Fig. 1g and Supplementary Fig. 1). On 25,705 cells from 92 held-out validation donors, zero-shot text-prompted readout matched reference labels at 95.4% (98.5% at lineage level; Fig. 1h and Supplementary Fig. 1). Across 24,000 held-out cells, PRIMORA outperformed seven representation and integration methods in clustering and biological conservation while matching Harmony in batch correction without batch labels (Supplementary Fig. 1 and Supplementary Table 2). ^10,11^

Building on this unified representation, we partitioned the space into 1,500 Milo neighborhoods^22^ across 1,415 adults from six cohorts, identifying 616 age-associated neighborhoods among 1,168 single-identity neighborhoods (Fig. 1i): naive CD8 T, mucosal-associated invariant T (MAIT), and γδ T neighborhoods contracted, whereas GZMB^+^ CD8 effector-memory T (TEM), CD16 monocyte, and NK CD16high neighborhoods expanded. ^5,13^ Concurrently, 30 of 284 evaluable program-by-identity pairs shifted with age (Fig. 1j and Supplementary Fig. 1): MHC-II presentation rose across eight identities—including γδ T, CD4 TEM, GZMB^+^ CD8 TEM, regulatory T (Treg), MAIT, and NK CD56bright—persisting in T cells after adjusting for donor monocyte share (Supplementary Fig. 1), while proteostasis declined across ten identities. Whereas neighborhoods moved uniformly within most identities, naive CD4 T cells split into contracting and expanding neighborhoods across neighborhood scales (Fig. 1i).

### Naive CD4 T cells drift along an undivided continuum with age

Opposing neighborhood shifts within naive CD4 T cells could reflect subcluster turnover or continuous drift of an undivided population. Although expert annotations subdivide CD4 T cells into over ten subsets,^1^ we resampled donors across 120,000 reference CD4 T cells and nine Leiden resolutions to test cluster stability (Methods). Only the coarsest split into naive, memory, and Treg clusters was fully reproducible (Fig. 2a,b and Supplementary Fig. 2). At finer resolutions, Treg and CD4 TEM remained stable, whereas 77 of 80 subclusters split from naive or central-memory (TCM) CD4 T cells failed reproducibility gating. Across the other seven compartments, stable clusters likewise matched the 23 identities, with only NK CD16high, naive B, and CD14 monocytes splitting into pairs sharing the same dominant expert label (Supplementary Figs. 6–8 and Supplementary Table 3).

**Fig. 2.**
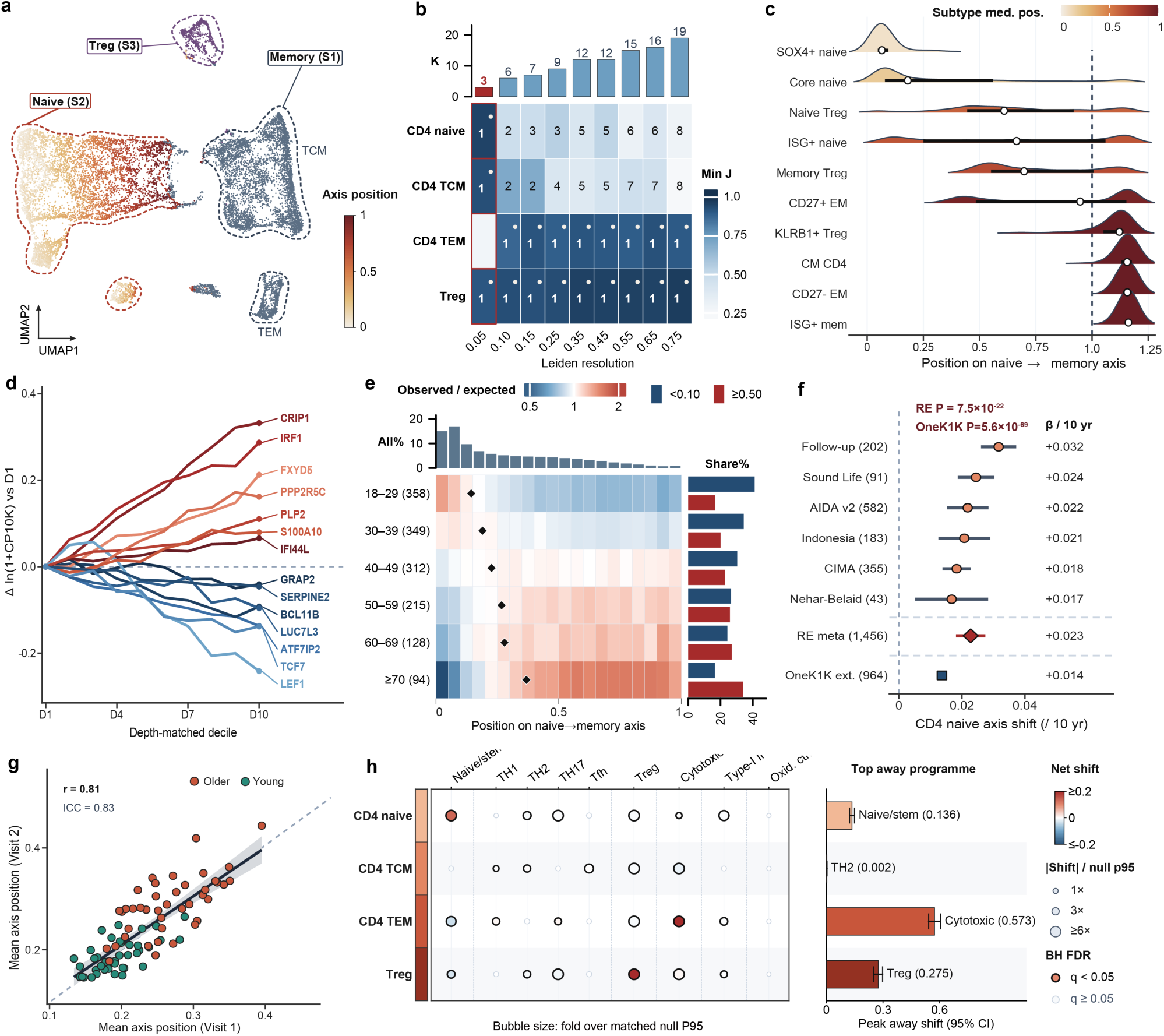
Naive CD4 T cells lack reproducible discrete subclusters and shift along a continuous naive-to-memory axis with age. **a**, UMAP of 14,450 reference CD4 T cells in PRIMORA space showing three stable clusters (S1–S3, dashed outlines), with naive cells colored by continuum position and memory and Treg clusters each in a single color. **b**, Cross-donor clustering stability across four CD4 T identities and nine Leiden resolutions (20 × 80% donor subsamples; color, lowest Jaccard index among ≥ 0.5% clusters; numbers, cluster counts; white dots, minimum Jaccard ≥ 0.75; top bars, total clusters). **c**, Axis distributions of 10 Sound Life expert subsets (≥ 30 cells; 20,677 cells across four CD4 T identities) ordered by median position (fill, median; dots and bars, median and IQR; vertical dashed line, axis endpoint). **d**, Depth-matched expression changes relative to Decile 1 across 10 axis deciles in held-out donors for the top seven increasing and decreasing genes selected in discovery donors. **e**, Age-stratified naive CD4 T distribution across 20 cohort-centered axis bins (1,456 donors, six cohorts; donor counts in parentheses; color, ratio to overall mean; diamonds, medians; top, overall mean; right, front-decile [blue] and rear-half [red] shares). **f**, Donor mean axis-position slopes per decade (95% CIs) across six internal cohorts (circles), random-effects meta-analysis (diamond), and OneK1K (square; donor counts in parentheses). **g**, Mean axis position across 81 Sound Life longitudinal pairs (median interval 548 days), colored by age group. **h**, *In silico* program occlusion across four CD4 T identities and nine programs (400 validation cells per identity; color, net displacement away from self-identity; size, fold over matched-random 95th percentile; dark rims, *q* < 0.05; right, top-displacing program with 95% CI). Axis coordinates 0 and 1 mark the 1st and 99th reference percentiles.

Variation within naive CD4 T cells instead followed a principal continuum explaining half of within-cluster variance from the naive core toward memory cells (Fig. 2a and Methods).^23^ Sound Life expert subsets ordered sequentially along this axis (Fig. 2c): recent-thymic-emigrant-like *SOX4*^+^ naive cells^8,24^ at the front (median 0.07), core naive cells next (0.18; 25% > 0.56), and memory subsets beyond 1.0 (1.16), with 17% of expert core naive cells mapping to CD4 TCM in the rear transition zone. Depth-matched comparison across axis ends identified 665 continuum-varying genes (Fig. 2d and Supplementary Table 3): *LEF1*, *TCF7*, *SATB1*, *CCR7*, *SOX4*, and CD31-encoding *PECAM1*^25^ declined, whereas *ANXA1*, *S100A4*, *CRIP1*, *AHNAK*, *ITGB1*, *IRF1*, and *STAT1* increased.

Across 1,456 adults from six cohorts, naive CD4 T cells shifted rightward with age (Fig. 2e): front-decile share fell from 41% (18–29 years) to 17% (≥ 70 years), while rear-half share doubled from 17% to 34%. Donor mean position advanced by +0.023 per decade across all six cohorts (Fig. 2f) and replicated in OneK1K (964 donors, +0.014 per decade, *P* = 6 × 10^−69^), with positive slopes across the 10th, 50th, and 90th percentiles in every cohort (Supplementary Table 3), retaining 89% of the slope after depth adjustment and 74% after adjusting for the naive-to-TCM ratio.^1,25^ Donor position was longitudinally stable across 81 Sound Life pairs around1.5 years apart (*r* = 0.81 Fig. 2g).

*In silico* program deletion showed that removing naive stemness genes (*CCR7*, *SELL*, *TCF7*, and *LEF1*) shifted naive CD4 T cells 10-fold further than matched random gene sets (Fig. 2h). By comparison, CD4 TEM cells depended on cytotoxic genes (43-fold), Treg cells depended on regulatory genes (84-fold), and CD4 TCM cells showed less than 2% of the naive shift, linking the rightward drift to stemness loss. Across all stable clusters in the atlas, within-cluster shifts explained at least 96% of the age slopes in 29 of the 30 pairs from Fig. 1j (Supplementary Table 3).

### Ordered CD8 T-cell states advance toward cytotoxicity with age

Unlike naive CD4 T cells, 18,275 unintegrated CD8 T cells from 1,484 donors across seven cohorts formed four distinct states ordered along a continuous trajectory from naive CD8 T through CD8 TCM and GZMK^+^ CD8 TEM to GZMB^+^ CD8 TEM (Fig. 3a),^26,27^ with adjacent PAGA connectivities of 0.20, 0.11, and 0.13 versus near-zero otherwise (Fig. 3b).^28^ Fifteen-nearest-neighbor same-cohort fraction dropped from 96% in unintegrated expression to 52% in PRIMORA (50% in Harmony), while same state purity reached 97.8% (93.5% in Harmony).

**Fig. 3.**
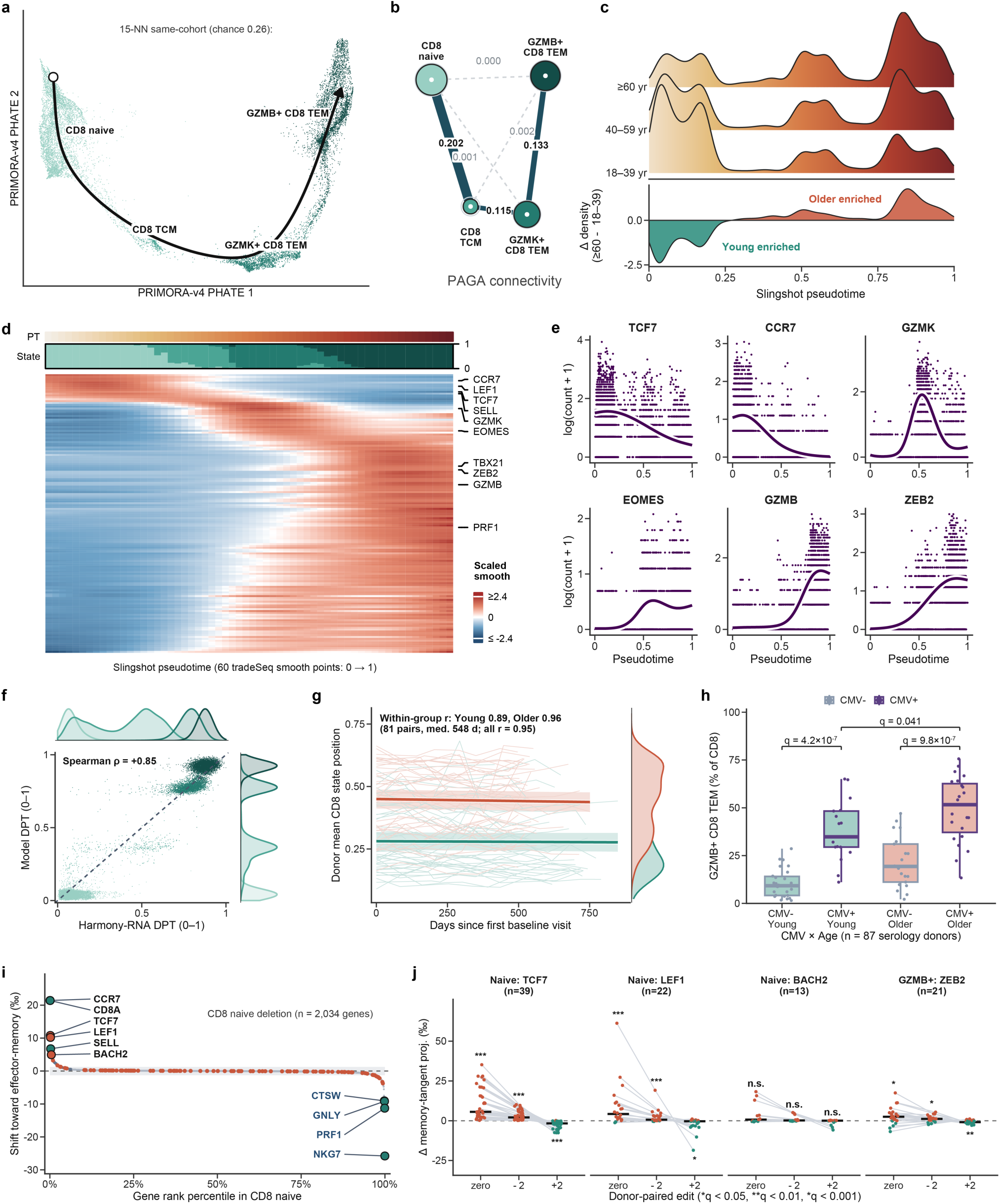
Four CD8 T-cell states align along a canonical differentiation trajectory and advance toward terminal effector states with age. **a**, PHATE embedding of 18,275 unintegrated CD8 T cells from 1,484 donors across seven cohorts colored by identity, black curve shows the slingshot trajectory toward GZMB⁺ CD8 TEM , with 15-nearest-neighbor same-cohort fractions noted above.. **b**, PAGA state connectivity graph (line width and labels indicate connectivity, dashed lines indicate near-zero links). **c**, Cell density along pseudotime across three age strata (top) and density difference between ≥ 60 and 18–39 years (bottom). **d**, Smoothed standardized expression heatmap of the top 150 tradeSeq trajectory-associated genes ordered by peak pseudotime across 60 bins, with identity shares above. **e**, Single-cell expression and smoothed curves along pseudotime for six representative genes. **f**, Concordance between diffusion pseudotimes inferred independently from Harmony-integrated expression (x axis) and PRIMORA representations (y axis; Spearman *ρ* = 0.85, *n* = 18,275 cells), with peak-normalized identity densities on the margins. **g**, Longitudinal trajectories of donor mean CD8 pseudotime across 81 Sound Life pairs (median interval 548 days; lines and ribbons show mixed-effects fits and 95% CIs). **h**, GZMB⁺ CD8 TEM share of total CD8 T cells stratified by CMV serostatus and age (87 donors; *q* values from HC3 robust linear models). **i**, Ranked displacement toward effector memory upon single-gene deletion across 2,034 expressed genes in naive CD8 T cells (160 cells, 42 donors; gray band marks 95% interval of detection-matched neutral genes). **j**, Donor-paired displacements after gene deletion (zero), −2-bin downregulation, or +2-bin upregulation for *TCF7*, *LEF1*, and *BACH2* in naive CD8 T cells and *ZEB2* in GZMB⁺ CD8 TEM (*q* < 0.05, \*\**q* < 0.01, \*\*\**q* < 0.001; n.s., not significant; Wilcoxon signed-rank test, BH-adjusted across 12 tests).

Pseudotime shifted from early positions at ages 18–39 toward late effector states at ages 60 and older (Fig. 3c and Supplementary Fig. 3),^9,13^ tracking sequential waves from *CCR7*, *LEF1*, *TCF7*, and *SELL* to mid-trajectory *GZMK* and *EOMES* and terminal *TBX21*, *ZEB2*, *GZMB*, and *PRF1* (Fig. 3d,e),^29,30^ concordant with Harmony diffusion pseudotime (Spearman *ρ* = 0.85; Fig. 3f and Supplementary Fig. 3). Donor mean position was highly stable across 81 Sound Life pairs (*r* = 0.95; 0.89 at ages 25–35 and 0.96 at ages 55–65; Fig. 3g), while CMV seropositivity elevated GZMB^+^ CD8 TEM share by 27–29 percentage points across both age strata (87 donors; Fig. 3h).^14^

After deleting each of 2,034 expressed genes in naive CD8 T cells, *CCR7*, *CD8A*, *TCF7*, *LEF1*, and *SELL* drove the strongest shifts toward effector memory (*BACH2* ranked ninth). ^31,32^ Conversely, deleting *NKG7*, *PRF1*, and *GNLY* shifted cells back toward the naive state (Fig. 3i and Supplementary Fig. 3). Donor-level multi-bin editing further confirmed bidirectional dose responses for *TCF7* and *LEF1*, along with a concordant trend for *BACH2* (13 donors, *q* = 0.10). By contrast, *in silico* editing of *ZEB2* in GZMB⁺ CD8 TEM cells produced shifts opposite to murine developmental knockout phenotypes (deletion *q* = 0.03, +2 bins *q* = 0.003; Fig. 3j), ^30^ distinguishing steady-state co-expression dependencies from downstream cascades triggered by developmental knockouts.

### Immune proportions condense into two stable aging trait axes

Across 1,473 adults from seven cohorts, the first principal component (PC1) primarily captured the overall compositional balance between myeloid and lymphoid cells. By contrast, age-related compositional variation was concentrated along two orthogonal axes, PC2 and PC3: PC2 contrasted naive CD8 and CD4 T cells against GZMK⁺ CD8, GZMB⁺ CD8, and CD4 TEM cells (within-cohort *r* = 0.51), whereas PC3 contrasted MAIT and γδ T cells against B cells (*r* = 0.39; Fig. 4a,b and Supplementary Fig. 4).^5^ Across 81 longitudinal Sound Life pairs,^1^ proportions were highly stable (*r* = 0.97 for naive CD8 T; 0.96, 0.94, and 0.93 for GZMB^+^ CD8, MAIT, and GZMK^+^ CD8; Fig. 4c). Age correlated strongest with naive CD8 T (*r* = −0.60), CD16 monocytes (+0.35), and MAIT (−0.33), whereas CMV coupled selectively to GZMB^+^ over GZMK^+^ CD8 TEM (*r* = 0.73 versus 0.38; 87 donors; Fig. 4d). Sex-by-age interactions were absent except in CD14 monocytes internally (0.11 difference per decade, *q* = 2.8 × 10^−4^; Fig. 4g), which did not replicate in OneK1K or Terekhova (*P* = 0.78 and 0.59; Supplementary Fig. 4).

**Fig. 4.**
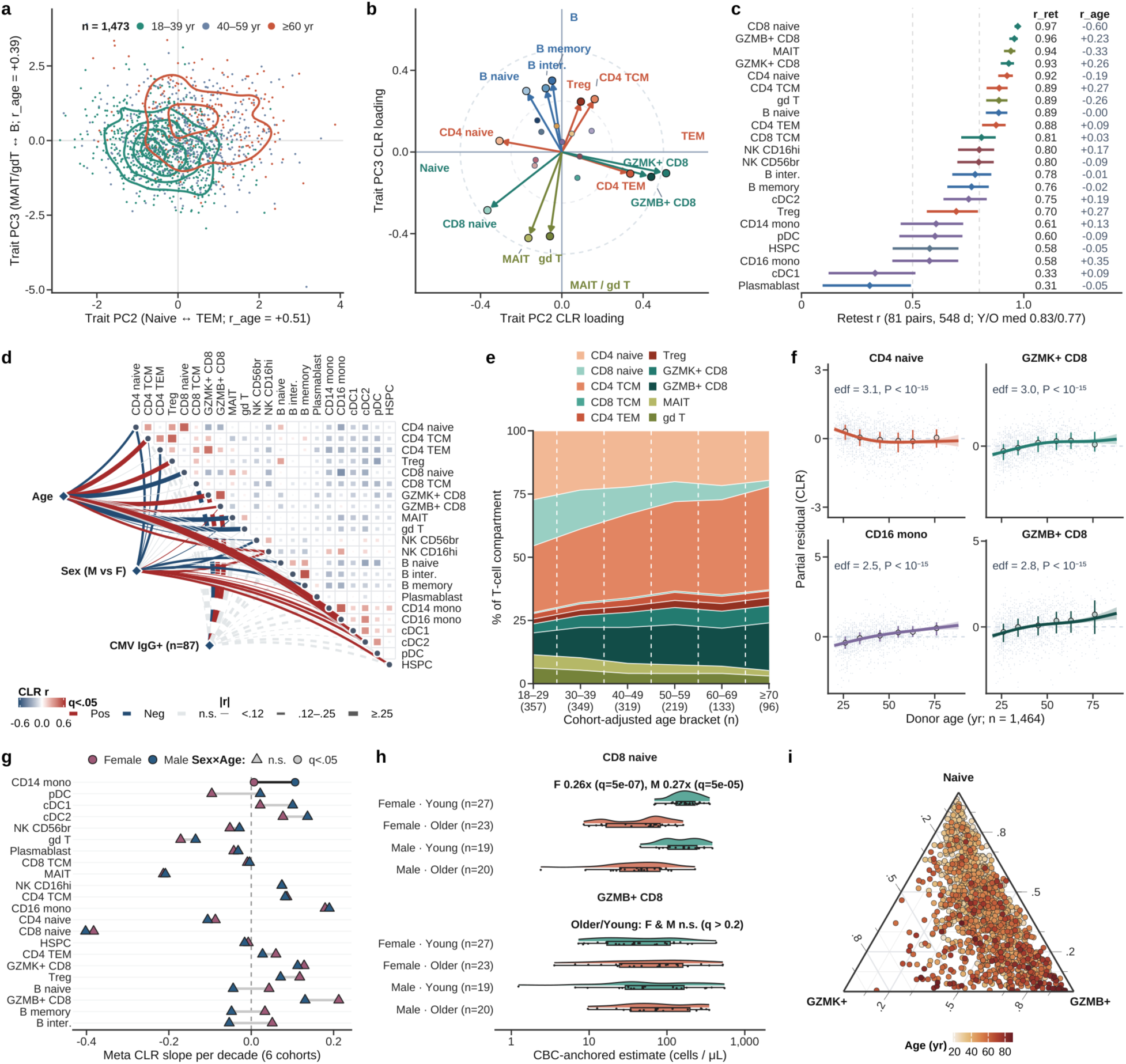
Immune cell proportions organize into two longitudinally stable aging trait axes. **a**, Distribution and age-group density contours of 1,473 adult donors on compositional PC2 and PC3 (within-cohort age correlations *r* shown on axes).**b**, Loadings of 22 immune identities on compositional PC2 and PC3 (arrows label top 12 identities; dashed circles mark 0.25 and 0.50). **c**, Longitudinal retest correlations and 95% CIs across 22 identities in Sound Life (81 pairs, median 548 days apart) alongside within-cohort age correlations (Y/O denotes median retest *r* in young/older groups). **d**, Associations between host factors (age and sex meta-analyzed across six cohorts; CMV across 87 typed donors, dashed links; gray *q* ≥ 0.05) and 22 CLR proportions, with inter identity correlation matrix at upper right. **e**, Cohort-adjusted T-cell compartment shares across adult age brackets (donor counts in parentheses). **f**, Generalized additive model smooth trajectories and 95% bands across age (1,464 donors aged 20–88 years, cohort fixed effects) overlaid with donor partial residuals and six-bin medians ± IQRs (edf, effective degrees of freedom). **g**, Male versus female compositional age slopes per decade across six cohorts (circles indicate sex-by-age interaction *q* < 0.05). **h**, Complete-blood-count-derived absolute cell counts per microliter of blood in Sound Life stratified by sex and age group. **i**, Ternary shares of naive, GZMK⁺, and GZMB⁺ CD8 T cells per donor colored by age. All proportions are centered log-ratio (CLR) transformed.

From ages 18–29 to 70 and older, naive CD8 T share of T cells fell from 18.3% to 2.6%, whereas CD4 TCM rose from 26.3% to 40.7% and GZMB^+^ CD8 TEM from 8.7% to 18.9% (Fig. 4e), consistent across cohorts and non-linear trajectories (1,464 donors aged 20–88 years; Fig. 4f,i, Supplementary Fig. 4, and Supplementary Table 4). Paired complete blood counts in Sound Life showed around 75% absolute loss of naive CD8 T cells between ages 25–35 and 55–65 (170 to 44 cells per μl in women; 150 to 41 cells per μl in men) without significant absolute gain in GZMB^+^ CD8 TEM (1.3 to1.5-fold, *P* = 0.17 and 0.70; Fig. 4h), indicating that proportional effector skewing primarily reflects absolute naive T-cell loss.^13^

### Intrinsic T-cell remodeling decouples from proportional turnover

Within-identity pseudo-bulk meta-analysis across six cohorts (Methods) identified 1,510 age DEGs, 87% in T cells (Fig. 5a,b): γδ T (413: 300 up, 113 down), naive CD4 T (320), Treg (147), and CD4 TEM (105) led, versus 12 in CD14 monocytes and 6 in naive B cells, achieving 86%/81% (γδ T) and 84%/86% (naive CD4 T) directional concordance in OneK1K and Terekhova (Fig. 5a, Supplementary Fig. 4, and Supplementary Table 5). Across the 22 identities, Compositional age slopes and internal age-DEG counts were not synchronized (Spearman *ρ* = 0.47; donor-adjusted *ρ* = 0.37; Fig. 5c): steeply depleted naive CD8 T cells showed only 87 DEGs and expanded CD16 monocytes showed only 25, indicating limited internal change; by contrast, compositionally stable naive CD4 T cells exhibited 320 DEGs and extensive intrinsic remodeling.^1^ Co-depleted γδ T and MAIT cells also underwent marked internal shifts, with 413 and 50 DEGs, respectively (Supplementary Fig. 5), whereas NK, B, and dendritic-cell subsets each showed ≤ 34 DEGs (Supplementary Figs. 6–9).

**Fig. 5.**
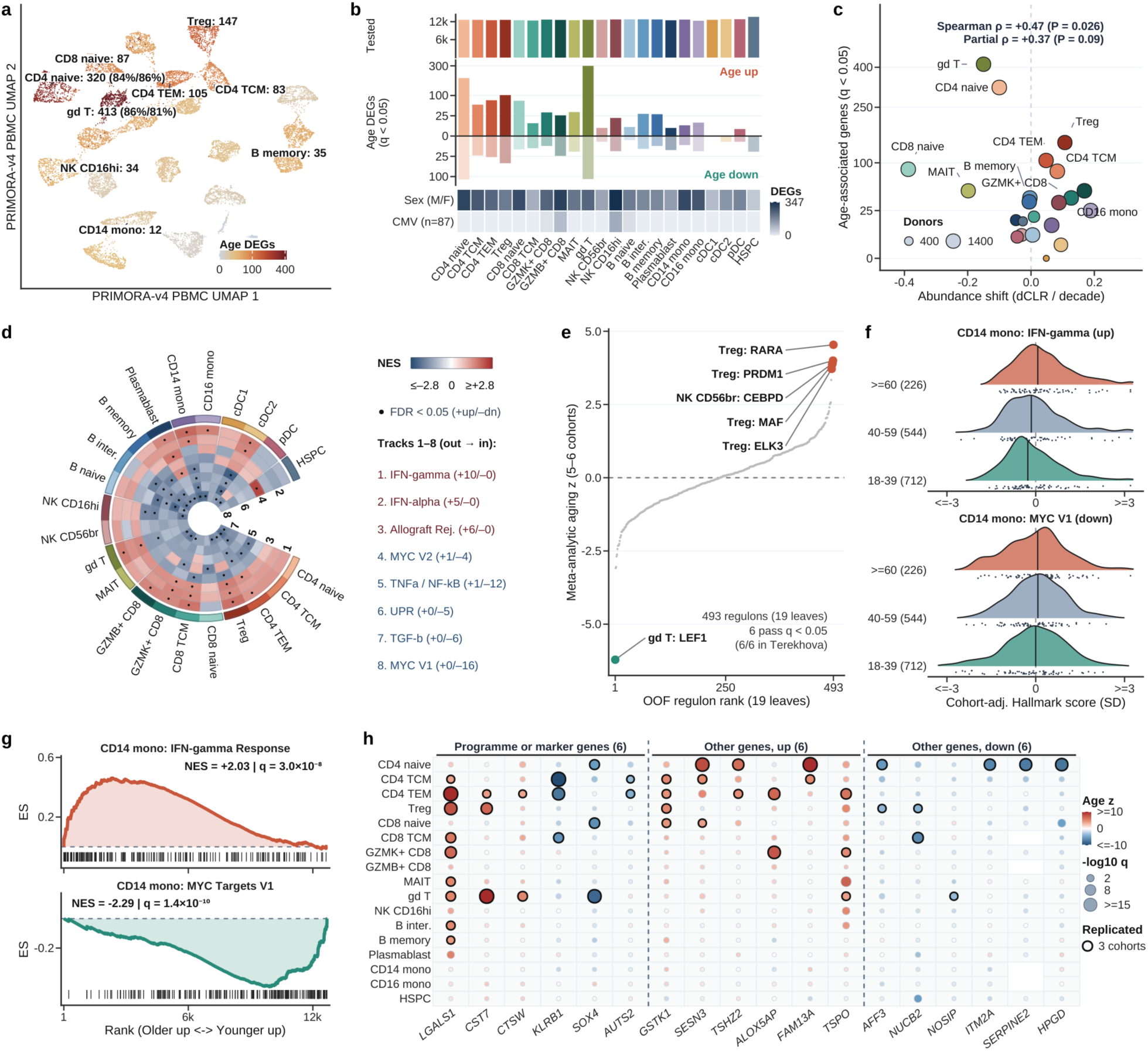
Cell-intrinsic transcriptional aging concentrates in T cells and decouples from proportional loss. **a**, Number of significant age DEGs projected onto the reference UMAP, with directional concordance rates in OneK1K and Terekhova shown in parentheses. **b**, Number of tested genes (top), age-upregulated and age-downregulated DEGs, and sex- or CMV-associated DEGs (bottom; CMV in 87 donors) across 22 identities. **c**, Square-root age DEG count versus compositional age slope across 22 identities (point size indicates donor count; rank and donor-adjusted partial correlations above). **d**, Circular heatmap of NES values for the top eight MSigDB Hallmark gene sets across 22 identities (rings 1–8 from outer to inner; black dots indicate FDR < 0.05). **e**, Ranked meta-analytic age *z* scores across 493 out-of-fold pySCENIC regulons in 19 identities, highlighting the six FDR-significant regulons. **f**, Donor score distributions for Hallmark IFN-γ response (top) and MYC targets (bottom) in CD14 monocytes across three age groups. **g**, Running enrichment curves for IFN-γ response (top) and MYC targets (bottom) in CD14 monocytes. **h**, Representative age DEGs significantly replicated across both external cohorts. Black rims indicate genes passing internal FDR correction and reaching *P* < 0.05 with concordant direction in both OneK1K and Terekhova; the left six are top program or canonical marker genes, and the right twelve are top non-program genes.

MSigDB Hallmark enrichment^33^ showed widespread MYC target downregulation (16/22 identities, NES = −1.37 to −2.29) alongside IFN-γ (10 identities) and IFN-α (5 identities) upregulation (Fig. 5d), exemplified in CD14 monocytes (NES = +2.03 and −2.29; Fig. 5f,g), whereas negative TNFα–NF-κB enrichment (12 identities) reflected *ex vivo* handling-sensitive transcripts (*NFKBIA*, *TNFAIP3*)^34^ (Methods). Out-of-fold SCENIC^15^ identified 6 of 493 regulons passing FDR—falling *LEF1* in γδ T, rising *RARA*, *PRDM1*, *MAF*, and *ELK3* in Treg,^35^ and rising *CEBPD* in NK CD56bright (Fig. 5e)—all sign-concordant in OneK1K and Terekhova (Supplementary Fig. 4 and Supplementary Table 5).

Stringent external replication (OneK1K and Terekhova) confirmed 212 of 1,311 evaluable pairs (Fig. 5h and Supplementary Table 5), including upregulated *LGALS1* across nine identities and downregulated *SOX4* (naive CD4/CD8, γδ T)^8,24,36^ and *KLRB1*. Notably, 144 of the 212 pairs (123 genes) lay outside all 18 programs and 67 canonical T-cell markers, concentrated in naive CD4 T (44) and γδ T (47). In naive CD4 T cells, 24 of the 44 genes belonged to the 665 continuum genes from Fig. 2d with 100% directional concordance, including rising *TSHZ2*, *SESN3*, and *FAM13A* and falling *AFF3* and *SERPINE2*.,^1,37^ In effector T cells, upregulation of *ALOX5AP* and *TSPO* in CD4 TEM and GZMK⁺ CD8 TEM, as well as *ZEB2*, *GZMB*, and *KLRF1* in γδ T cells, also replicated across cohorts. ^1,38,1,38^

### In silico editing resolves distinct T-cell aging substrates

Separate encoding of gene identity and expression bin enabled systematic deletion, downregulation, and upregulation across all 23 identities and 18,298 genes, yielding overall L2 shifts, self-centroid shifts, and shifts along nine cross-validated T-cell aging axes (Fig. 6a, Supplementary Fig. 4, Supplementary Table 6, and Methods).^18^ Perturbation responses were symmetric, graded, and reproducible. In naive CD8 T cells, gene deletion opposed +1-bin upregulation (*ρ* = −0.58 across 8,754 genes; 98% opposite among the top 497; Fig. 6b), while −1- and +1-bin perturbation vectors showed median cosine similarities of −0.94 to −0.97 across all 23 identities (Supplementary Fig. 4). multi-step transcription factor edits also produced monotonic shifts along the aging axis (Fig. 6d), and split-half donor rankings were consistent across identities (*ρ* = 0.41–0.84 for self-centroid shifts; *ρ* = 0.54–0.92 for aging-axis shifts; Fig. 6g).Lineage markers induced 2.2-fold larger median L2 shifts than matched background genes (Fig. 6f), and deletion self-centroid rankings recovered canonical lineage transcription factors (Fig. 6h and Supplementary Figs. 2, 3, and 5–9): *FOXP3* and *IKZF2* in Treg,^39^ *LEF1* and *TCF7* in naive CD4 T, *RORC* and *ZBTB16* in MAIT, *ZBTB16* in γδ T, *EOMES* in GZMK^+^ CD8 TEM,^5^ *ZNF366* and *IRF8* in cDC1,^40^ *IRF7* and *IRF8* in pDC, *IRF8*, *SPIB*, and *TCF4* in ASDC,^41^ and *GATA3* and *TCF7* in NK CD56bright, whereas mature B, NK CD16high, and CD14 monocytes prioritized homeostatic and effector factors (Supplementary Figs. 6–8).

**Fig. 6.**
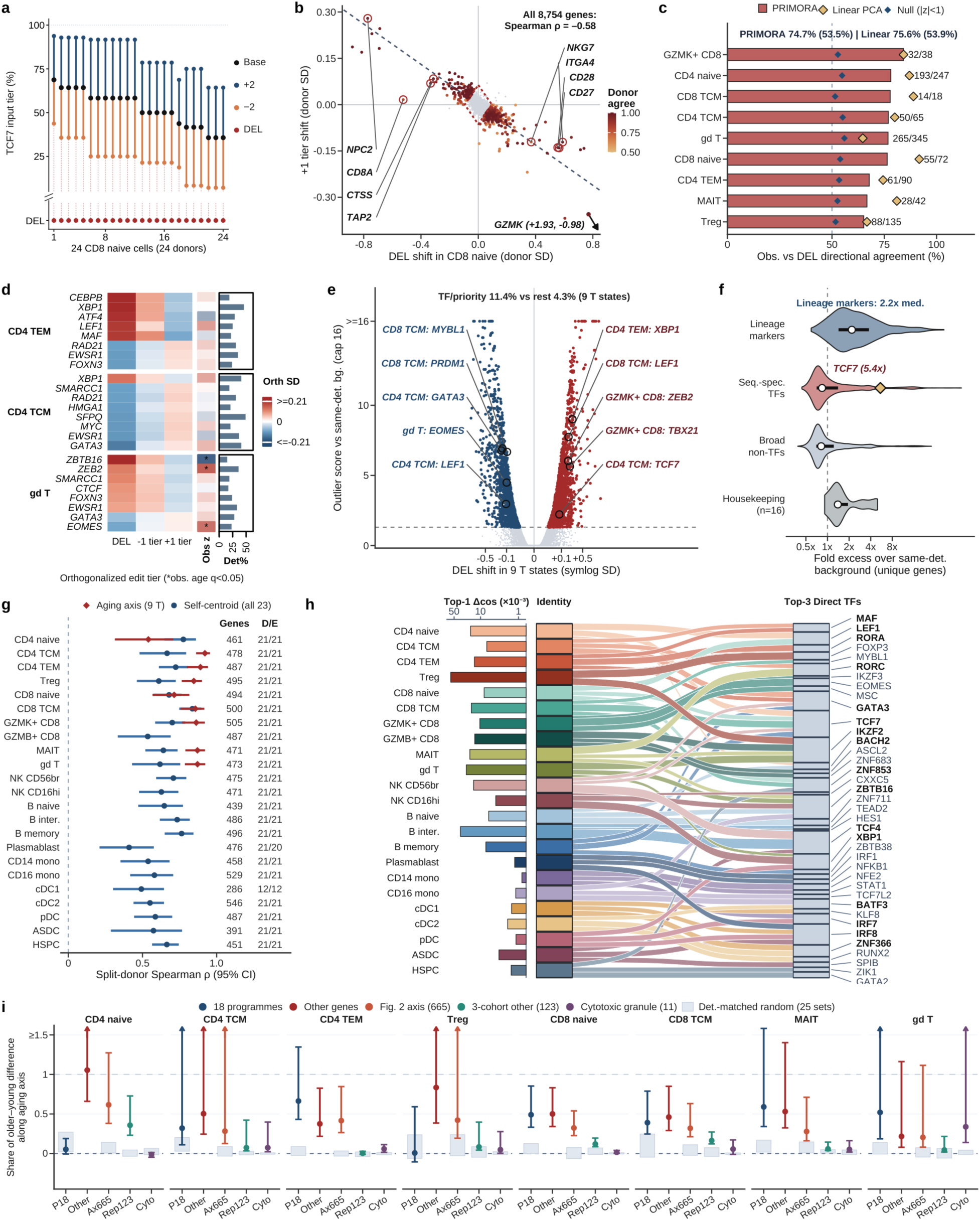
In silico single-gene and module editing resolves lineage transcription factors and distinct aging-gap substrates. **a**, Input-bin editing schematic showing original *TCF7* expression bins (black dots) and +2-bin, −2-bin, and deleted target bins across 24 naive CD8 T cells from 24 donors. **b**, Aging-axis displacements upon gene deletion (x axis) versus +1-bin upregulation (y axis) across 8,754 genes in naive CD8 T cells (*GZMK* off-scale at lower right; red dashed box encloses 95% of non-transcription-factor genes). **c**, Directional concordance between deletion aging-axis shifts and empirical aging slopes across nine T-cell identities, compared against a 20-PC linear expression baseline (light diamonds) and age-invariant |*z*| < 1 genes (dark diamonds), with concordant/total gene counts shown beside each bar. **d**, Bidirectional aging-axis shifts upon deletion, −1 bin, and +1 bin edits for representative transcription factors in CD4 TEM, γδ T, and CD4 TCM alongside empirical age *z* score and detection rates. **e**, Aging-axis displacement versus detection-calibrated outlier statistics upon single-gene deletion across nine T-cell identities. **f**, Fold overall L2 displacement relative to detection-matched background across four gene categories. **g**, Split-donor rank correlations and jackknife 95% CIs for self-centroid readouts (blue, 23 identities) and aging-axis readouts (red, nine T-cell identities). **h**, Alluvial mapping between all 23 identities (left) and their top three transcription factors ranked by self-centroid cosine drop upon deletion (right, 38 unique factors; bold denotes factors shared by at least two identities; left bars show top-factor cosine drop). **i**, Fraction of the young (under 40 years) versus older (60 years and older) aging-axis gap transferred by within-cohort exchange of five gene modules (net of same-age swaps) across eight permutation-qualified T-cell identities;Circles show 10-pairing means, error bars show 1,000-iteration donor-bootstrap 95% CIs, gray bands show the range of 25 size and detection matched random sets.

Along the nine T-cell aging axes, outlier deletion shifts highlighted *LEF1*, *TCF7*, *TBX21*, *ZEB2*, and *EOMES* (Fig. 6e) ; deleting age-downregulated genes (*SOX4*, *ZBTB16*, *TCF7*) shifted representations toward the older pole, whereas deleting age-upregulated genes (*EOMES*, *PRDM1*) shifted them toward the younger pole. Across 1,052 evaluable age DEGs, 786 (75%) matched empirical aging directions, exceeding age-invariant genes (52%–56%) and matching a 20-PC linear model (76%; Fig. 6c); concordance reached 78% (193/247) in naive CD4 T, 77% (265/345) in γδ T, and 76% (55/72) in naive CD8 T. Swapping specific gene modules between cohort-matched young (under 40 years) and older (60 years and older) cells,net of same-age swaps (Fig. 6i and Methods) , revealed distinct drivers across T-cell identities. In naive CD4 T cells, all 18 curated programs transferred only 5% of the aging gap (random 15%), whereas non-program genes transferred the full gap: the 665 continuum genes carried 62% (random 8%) and the 123 replicated non-program genes carried 36% (random 1%). Conversely, curated programs carried 66% of the aging gap in CD4 TEM, 52% in γδ T (with 34% from the 11-gene cytotoxic granule program), and ∼50% in naive CD8 T (Supplementary Table 6).

### Cytokine stimulation and vaccination validate dynamic readouts

Encoding 24,413 unmodeled leukocytes from eight systemic lupus erythematosus donors cultured for 6 h with or without interferon-β (IFN-β)^42^ tested whether identity and program readouts separate stable lineage assignment from acute activation: four-lineage concordance with author annotations remained high both in control cells (97.9%) and after stimulation (94.4%; Fig. 7a). Simultaneously, the interferon response program rose across all seven lineages and all eight donors (for example, from 0.54 to 0.92 in CD4 T cells), ranking first among all 18 programs in six of seven lineages alongside uniform increases in MHC-I antigen processing (Fig. 7b, Supplementary Fig. 10, and Supplementary Table 7).

**Fig. 7.**
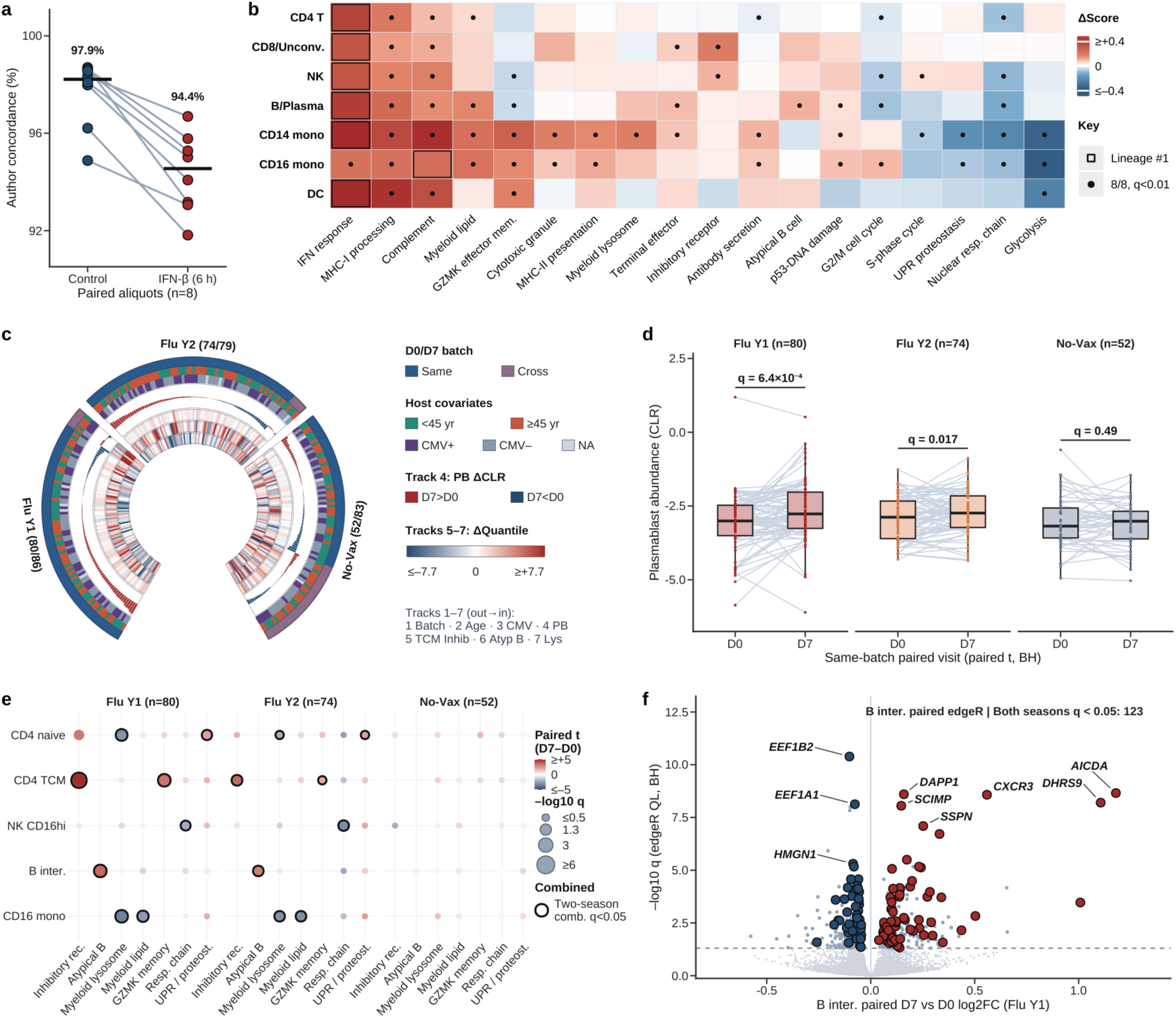
In vitro interferon stimulation and in vivo influenza vaccination validate stable identity and dynamic program readouts. **a**, Four-lineage concordance between PRIMORA readouts and author annotations across eight paired control and 6-h IFN-β-stimulated SLE PBMC samples (24,413 cells). **b**, Mean program-head changes (stimulated minus control) across 18 programs and seven lineages (circles indicate *q* < 0.01 with 8/8 donor concordance; black boxes mark top-responding program per lineage). **c**, Paired longitudinal design in Sound Life across Season 1 vaccinated (80 same-batch pairs), Season 2 vaccinated (74 pairs), and unvaccinated control windows (52 pairs), showing batch, age, CMV status, plasmablast change, and three program shifts from outer to inner rings. **d**, Paired Day 0 versus Day 7 plasmablast CLR proportions across the three cohorts (paired *t*-test *q* values). **e**, Paired *t* statistics across representative identity-by-program pairs (black rims mark the eight pairs with combined *q* < 0.05, concordant seasonal *P* < 0.05, and no change in unvaccinated controls). **f**, Paired Day 7 versus Day 0 gene expression changes in intermediate B cells (Season 1; colored points mark the 123 genes significant at *q* < 0.05 with concordant sign in both seasons and unchanged in unvaccinated controls).

In Sound Life, comparing same-batch Day 0 and Day 7 PBMCs across two seasonal influenza vaccination campaigns (80 pairs in Season 1, 74 in Season 2, and 52 unvaccinated control-window pairs; Fig. 7c)^1,43^ detected post-vaccination plasmablast expansion (CLR +0.42 and +0.22) absent in unvaccinated controls (Fig. 7d). Across 278 evaluable identity-by-program pairs, eight shifted reproducibly in both seasons while remaining unchanged in controls (Fig. 7e and Supplementary Fig. 10). These were led by the inhibitory-receptor program (*PDCD1*, *TIGIT*, *CTLA4*) in CD4 TCM cells (paired *t* = 5.0 and 3.6; unvaccinated *t* = 0.1), consistent with day 7 expansion of PD-1⁺ICOS⁺ circulating follicular helper-like CD4 T cells,^44^ alongside the atypical B-cell program in intermediate B cells. Guided by these program shifts, paired differential expression across intermediate B, memory B, and CD4 TCM cells localized the strongest transcriptional response to intermediate B cells: 123 of 11,474 tested genes changed concordantly across both seasons without shifting in controls, led by 2.3- and 2.4-fold upregulation of *AICDA*—essential for class-switch recombination and somatic hypermutation^45^—and *CXCR3* (Fig. 7f and Supplementary Fig. 7).

### Surface proteomics and external cohorts validate the reference

Projecting transcriptomes alone from 16 unstimulated trimodal TEA-seq T-cell samples—(eight children aged 11–13 years and eight adults aged 55–65 years)^36^ onto the reference coordinates enabled orthogonal benchmarking against unseen same-cell surface proteins. across 331,553 predicted CD4 or CD8 T cells, transcriptomic calls matched surface CD4/CD8 phenotypes at 90.2%, rising to 95.7% among single-positive cells after excluding 5.7% protein double-positive or double-negative cells (Fig. 8a,b and Supplementary Table 8). By identity, agreement reached 95.8%, 97.3%, and 94.6% in naive CD4 T, Treg, and naive CD8 T cells compared with 73.1% in CD4 TEM and 77.5% in GZMB⁺ CD8 TEM cells (Fig. 8d); canonical markers localized to expected identities CD25 on Treg, TCR Vα7.2 on MAIT, and CD45RA, CD27, and CCR7 on naive subsets (Fig. 8c and Supplementary Fig. 10); Discordant cells primarily represented surface CD4^+^ cytotoxic T cells transcriptionally resembling GZMB^+^ CD8 TEM , accounting for under 5% in most samples and 14%–31% in three older adults.^46^

**Fig. 8.**
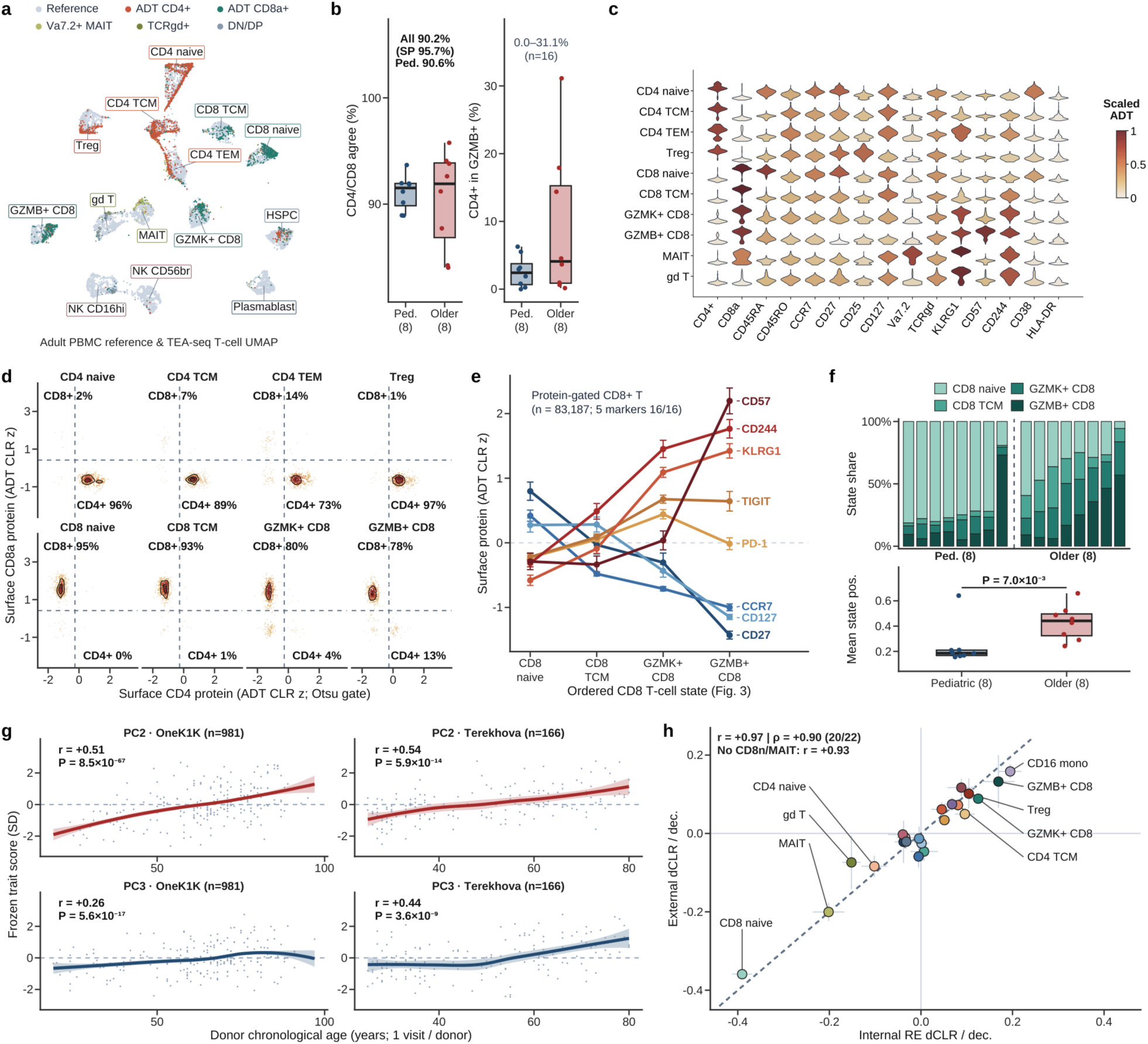
Single-cell surface proteomics and independent cohorts validate the unified reference across modalities and populations. **a**, Projection of unstimulated trimodal TEA-seq T cells onto the PRIMORA reference UMAP colored by protein-gated lineage (gray, reference cells). **b**, Per-sample CD4/CD8 lineage agreement with surface protein across all predicted CD4/CD8 T cells (left) and fraction of surface CD4⁺ cells among cells predicted as GZMB⁺ CD8 TEM (right). **c**, Standardized CLR distributions of 15 surface proteins across 10 predicted T-cell identities. **d**, Bivariate surface CD4 versus CD8a protein distributions across eight predicted T-cell identities (dashed lines mark gating thresholds; percentages indicate Concordant CD4⁺ or CD8⁺ share). **e**, Surface protein profiles (sample mean ± s.e.m.) across 83,187 protein-gated CD8⁺ T cells assigned to the four differentiation states. **f**, Per-sample four-state shares (top) and mean trajectory positions (bottom, Wilcoxon rank-sum test) across eight pediatric and eight older-adult TEA-seq samples. **g**, Frozen compositional PC2 and PC3 scores across age in the independent OneK1K (981 donors) and Terekhova (166 donors) cohorts (smooth fits and 95% bands). **h**, Concordance of compositional age slopes per decade across 22 identities between internal six-cohort meta-estimates (x axis) and external two-cohort meta-estimates (y axis; error bars show s.e.).

Projecting 83,187 protein-gated CD8^+^ T cells onto the four states from Fig. 3 reproduced the surface differentiation cascade across all 16 samples—sequential loss of CD27, CCR7, CD127, and CD28, terminal gain of KLRG1, CD244, and CD57, and peak PD-1 in GZMK^+^ CD8 TEM (Fig. 8e and Supplementary Fig. 10)^26^. Pediatric with 7 of 8 children spanning 0.16–0.21 versus 0.24–0.66 in adults (*P* = 0.007; Fig. 8f).

Finally, applying the compositional trait loadings from Fig. 4 directly to the independent OneK1K (981 donors)^4^ and Terekhova (166 donors)^6^ cohorts reproduced age correlations along both axes (*r* = 0.51 and 0.26 in OneK1K; *r* = 0.54 and 0.44 in Terekhova; Fig. 8g) and yielded strong concordance of age slopes across all 22 identities (*r* = 0.97 between internal and external meta-estimates, 20/22 concordant in sign, Fig. 8h; *r* = 0.87 between external cohorts, Supplementary Fig. 4).

## Discussion

PRIMORA advances human peripheral immune aging atlases from static, separately integrated, cohort-specific datasets into an editable , unified foundation-model reference. Specifically, across 30.8 million cells, the model aligns discretized gene-expression bins with cell-identity and functional-state text. As a result, PRIMORA maps unintegrated datasets directly onto 23 immune identities and 18 continuous functional programs in a single forward pass, while controlling residual intra-identity batch variation through within-cohort modeling and random-effects synthesis.

Separating cell proportions from intrinsic states within this unified coordinate reveals pronounced asynchrony across organizational layers of immune aging. At the compositional level, inter-individual variation condenses into two longitudinally stable trait axes capturing naive-to-effector T-cell turnover and loss of MAIT and γδ T cells; Further along the CD8 T-cell differentiation trajectory, age shifts the overall distribution forward, whereas latent CMV infection selectively increases terminal GZMB^+^ relative to GZMK^+^ effector-memory subsets, consistent with multi-cohort analyses linking GZMK^+^/GZMB^+^ effector-memory balance to chronic viral exposure and health trajectories.^47^ By contrast, at the cell-intrinsic level, transcriptional remodeling concentrates in T cells and is not synchronized with proportional loss: severely depleted naive CD8 T cells change modestly internally, whereas minimally depleted naive CD4 T cells lack donor-reproducible subclusters and instead shift as a single population along a longitudinally stable naive-to-memory continuum. Cluster granularity in continuous populations should therefore be governed by cross-donor resampling stability rather than preset high resolutions that fragment continuous drift into non-reproducible subclusters. At the molecular level, over half of externally replicated non-program aging genes in naive CD4 T cells—including upregulated *TSHZ2* and *FAM13A* and downregulated *AFF3* and *SERPINE2*—progress along this continuum and carry about 62% of the young-versus-older aging-axis gap upon *in silico* module exchange, whereas curated effector programs carry 52%–66% of the gap in γδ T and CD4 TEM cells, establishing distinct molecular substrates of aging in naive versus effector T cells.

Building on this unified representation, systematic input editing across all 23 identities adds a queryable attribution layer that prioritizes canonical lineage transcription factors—including *FOXP3*, *TCF7*, *RORC*, *ZBTB16*, and *TCF4*—and aligns directionally with empirical aging gradients. Importantly, because the encoder is pretrained on steady-state observational transcriptomes, input editing quantifies how strongly specific genes or modules sustain cell representations on observed manifolds rather than predicting downstream transcriptional cascades after genetic knockout; Accordingly, steady-state deletion shifts differ from *in vitro* activated T-cell knockouts, leukemic CRISPRi screens, and developmental *Zeb2* deletion^16,30,48^ (Methods and Supplementary Table 6). Thus, positioning *in silico* editing as steady-state manifold attribution and candidate prioritization—iteratively calibrated against expanding primary human perturbation atlases^17^—bridges population atlases and targeted functional experiments.

Crucially, external validation across IFN-β stimulation, longitudinal influenza vaccination, trimodal TEA-seq proteomics, and independent cohorts demonstrates that a single forward pass decouples stable lineage identity from acute program activation and guides downstream discoveries such as day 7 *AICDA* induction in intermediate B cells. Looking ahead, incorporating pediatric, extreme-longevity, and disease cohorts alongside surface-protein, chromatin, and adaptive receptor modalities will further link clonal dynamics to continuous states, while the dual-encoder pretraining framework readily generalizes to solid-organ aging atlases. Together with its open web portal, PRIMORA transforms population immune atlases from static cluster catalogs into an editable, queryable reference for quantifying immune aging, evaluating interventions, and nominating candidate regulators.

## Methods

### Reference corpus and paired text construction

The pretraining corpus comprised 30,825,975 PBMCs from 1,876 healthy donors across 19 publicly available human scRNA-seq cohorts (publications, accessions, platforms, and sample sizes in Supplementary Table 1); for disease cohorts, only healthy control donors were included. Major cohorts included Sound Life and its longitudinal follow-up,^1^ CIMA,^3^ and AIDA,^2^ together with 15 public cohorts spanning infancy to supercentenarians.^7,38,46^ Published raw count matrices were harmonized to HGNC gene symbols. Exact age was recorded for 1,840 donors. Within each cohort, ∼5% of donors were held out for validation and ∼5% for testing (92 donors each), leaving 1,692 donors for pretraining; test-set donors were excluded from all downstream analyses.

Original annotations were cross-checked and harmonized into 32 labels: 23 fine-grained immune identities consistently resolvable across cohorts (25,495,014 cells; Fig. 1f and Supplementary Fig. 1) and 9 broader coarse labels; effector-memory CD8 T cells were divided into *GZMK*^+^ and *GZMB*^+^ identities, while cells with ambiguous lineage or conflicting annotations were excluded.

### Model architecture and pretraining objectives

PRIMORA uses a dual-encoder multimodal pretraining architecture comprising a gene-expression encoder, a text encoder, and a continuous program head (Fig. 1b). The expression encoder is a 12-layer, 512-dimensional Transformer jointly encoding gene identity and discretized expression level,^19^ pretrained end-to-end across the 19-cohort PBMC corpus. Because gene-identity and expression-bin embeddings are summed, individual genes or modules can be modified independently while holding other inputs fixed. The text encoder (PubMedBERT projected to 512 dimensions) and expression encoder output layer-normalized, L2-normalized CLS embeddings into a shared spherical space.

### Unified coordinate, identity readout, and representation benchmarking

For the center panorama in Fig. 1f, UMAP was fitted on held-out validation cells sampled in natural blood proportions across the top 36 principal components (PCs; explaining 95.6% variance and preserving all 18 state axes; 26,105 cells from 92 donors displayed); within-compartment nearest-neighbor graphs, continuum axes, and neighborhood analyses used the top 20 PCs of PRIMORA representations fitted once on donor-balanced reference cells. Cell identity was read out without training classifiers either by maximum cosine similarity to the 23 identity text embeddings (evaluated on 25,705 cells from 92 validation donors with donor-bootstrap 95% confidence intervals; Fig. 1g) or by maximum cosine similarity to the 23 training-set reference centroids (used for all external datasets). Representation benchmarks on 24,000 validation cells compared eight representations—PRIMORA, scGPT,^19^ scVI,^49^ Harmony,^11^ Seurat RPCA,^50^ Scanorama, fastMNN, and unintegrated expression—using cohort as batch under unscaled scIB metrics^10^ (Supplementary Table 2).

Cluster-free abundance testing (Fig. 1h) followed Milo:^22^ baseline adult cells were partitioned into 1,500 *k*-means neighborhoods in 20-PC space, donor neighborhood counts were CLR-transformed and regressed on age (per decade) within each of six adult cohorts adjusting for sex and log total cells with HC3 robust standard errors, and slopes were combined via DerSimonian–Laird random-effects meta-analysis across the 1,168 neighborhoods with ≥ 70% single-identity purity and ≥ 3 evaluable cohorts (replicated at 500 and 3,000 neighborhoods). Age effects on programs (Fig. 1i) regressed donor-by-identity mean program-head outputs on age within cohorts followed by random-effects meta-analysis and Benjamini–Hochberg false discovery rate (FDR) correction across 284 evaluable pairs, with sensitivity models controlling for log monocyte share and B-cell share (Supplementary Fig. 1).

### Subcluster stability screening and the naive CD4 T-cell continuum

Stability screening was performed independently across eight compartments (CD4 T, CD8 T, unconventional T, NK, B, monocytes, dendritic cells, and HSPCs) using donor-balanced reference cells (120,000 for CD4 T, 11,506 for HSPCs, and 60,000 each otherwise) clustered on 15-nearest-neighbor graphs across nine Leiden resolutions (0.05–0.75). At each resolution, 80% donor subsampling without replacement was repeated 20 times, defining reproducibility as a mean best-match Jaccard index of at least 0.75. Each compartment selected the highest resolution at which all clusters comprising at least 0.5% of cells were stable, drew < 80% of cells from any single cohort after donor balancing, and appeared in > 50% of donors across at least three cohorts (Supplementary Table 3). Expert fine subsets were taken from Sound Life annotations.^1^

The naive CD4 T-cell continuum axis was defined as PC1 of 3,000 naive-cluster reference cells in 20 PC space oriented toward the memory centroid and scaled to 0 -1 at the 1st and 99th percentiles. Donor mean positions (adult donors with at least 25 naive CD4 T cells across six major cohorts with at least 35 donors) were regressed on age, adjusting for sex and log cell count, and combined by random-effects meta-analysis, with external replication in OneK1K, sensitivity analyses further adjusted for sequencing depth (log₁₀ UMI) and the naive-to-TCM ratio (Supplementary Table 3). Retest ICC was estimated across 81 Sound Life pairs sampled at least 300 days apart. Continuum-associated genes (Fig. 2d) compared the top three versus bottom three axis deciles within matched donor and UMI deciles across half of the donors (identifying 665 genes at *q* < 0.05 among 8,458 tested genes) and evaluated sign concordance in the held-out half. Program occlusion (Fig. 2h) deleted all genes of nine candidate programs across the four CD4 T-cell identities in 92 validation donors, comparing net displacement along self-identity unit vectors against 1,000 size- and expression-matched random gene sets.

### CD8 T-cell differentiation trajectory

Trajectory analyses used 18,275 CD8 T cells from 1,484 baseline adult donors across seven cohorts (8,455 naive, 440 TCM, 3,134 GZMK^+^ TEM, and 6,246 GZMB^+^ TEM). PHATE,^27^ PAGA,^28^ diffusion pseudotime, and slingshot (rooted solely at naive CD8 T, scaled to 0–1) were computed on the 20 PCs. Trajectory-associated genes were tested via tradeSeq^29^ on 4,500 cells across 365 candidate genes (339 significant; top 150 ordered by peak pseudotime in Fig. 3d) and benchmarked against diffusion pseudotime on 2,000 highly variable genes integrated by Harmony (Fig. 3f). Donor positions weighted identity mean projections by cell count; longitudinal stability used 81 Sound Life pairs (median 548 days apart, excluding Day 7 post-vaccination draws), and CMV effects were tested across 87 serology-typed donors using HC3 linear models.

### Compositional and pseudo-bulk transcriptional aging analyses

Compositional principal component analysis (PCA) was performed on centered log-ratio (CLR)-transformed proportions across 22 identities (excluding ultra-rare ASDCs) in 1,473 adult donors (at least 500 cells per donor; seven cohorts), with fixed loadings projected onto external cohorts (Fig. 8g). Per-identity age slopes and sex-by-age interactions were estimated in six major cohorts (at least 40 donors) adjusting for sex and combined by random-effects meta-analysis; non-linear trajectories (Fig. 4f) were fitted across 1,464 donors aged 20–88 years using generalized additive models with cohort fixed effects. Absolute blood cell counts per microliter were obtained by multiplying Sound Life complete blood count lymphocyte counts by each identity’s share of total lymphocytes (Fig. 4h).

Pseudo-bulk differential expression averaged expression per donor and identity and regressed on age within major cohorts (at least 25 donors and an age span of at least 15 years), adjusting for sex, sequencing depth, and cell count, followed by random-effects meta-analysis and within-identity Benjamini–Hochberg FDR control. External replication (Fig. 5h) tested 1,357 internally filtered pairs (1,311 evaluable in both OneK1K and Terekhova), requiring concordant sign and |*z*| ≥ 1.96 in both cohorts; non-program genes were defined by excluding all 18 curated program gene sets and 67 canonical T-cell markers (Supplementary Table 5). Pathway analysis ranked genes by meta-analytic *z* score across all 22 identities against the 50 MSigDB Hallmark gene sets^33^ after excluding 22 ex vivo handling-sensitive genes^34^. Transcription factor regulons were inferred using five-fold cross-validated pySCENIC^15^, and out-of-fold activity scores were tested for age effects using the same meta-analytic framework (Supplementary Table 5).

### In silico input editing, aging-axis attribution, and module exchange

For gene *g* in cell input ***x***, edited input ***x̃*** either deleted *g* or shifted its bin by *k* steps along the cell’s observed bin ladder while holding remaining tokens fixed, yielding:

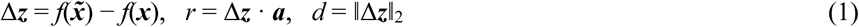

where *f* is the expression encoder, *d* is overall L2 displacement, and *r* projects Δ***z*** onto unit direction ***a***: self-centroid direction, CD8 naive to TEM direction (Fig. 3i,j), or intra-identity aging axes fitted by ridge regression across nine cross-cohort validated T-cell identities (orthogonalized against self-centroid shifts):

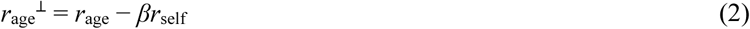

Atlas-wide attribution covered all 23 identities using age-stratified sampling, applying gene deletion and ±1-bin edits (plus ±2- and ±3-bin edits for 1,402 transcription factors and program genes), with *q* values calibrated against empirical distributions of detection-matched neutral genes. Split-donor reproducibility (Fig. 6g) was evaluated using rank correlations and jackknife confidence intervals across non-overlapping donor halves, and directional concordance (Fig. 6c) was benchmarked against age-invariant genes (|*z*| < 1) and an aging axis built from the top 20 linear expression PCs.

Within cohort module exchange (Fig. 6i) paired cells between young (under 40 years) and older (60 years and older) donors, bidirectionally swapped target gene modules net of same-age swaps, and read out the fraction of the aging gap transferred along independently fitted aging axes; eight identities passing 2,000 age permutations (*P* < 0.05) were evaluated using 1,000 donor-bootstrap confidence intervals alongside 25 size- and detection-matched random gene sets (Supplementary Table 6). Experimental perturbation comparisons evaluated cosine AUROC in primary human T-cell CRISPR knockouts (GSE119450) ^16^ and directional agreement across seven programs in Jurkat genome-wide CRISPRi screens (GSE264667) ^48^ (Supplementary Table 6).

### External perturbation and trimodal proteomic validation

External datasets underwent identical preprocessing, encoding, and centroid readout. IFN-β-stimulated PBMCs (GSE96583, 8 paired donors)^42^ used paired *t*-tests with FDR control across 126 lineage-by-program pairs. Sound Life influenza vaccination analyzed same-batch Day 0–Day 7 pairs via paired *t*-tests on plasmablast CLR shares and 278 evaluable identity-by-program quantile scores combined across two seasons by Stouffer’s method (requiring combined *q* < 0.05, concordant seasonal *P* < 0.05, and unvaccinated |*t*| < 2), plus paired edgeR tests on raw pseudo-bulk counts. Unstimulated TEA-seq samples (GSE214546, 16 samples)^36^ used standardized CLR antibody-derived tags (CD4/CD8a thresholds −0.25/+0.45 matching Otsu thresholds −0.26/+0.42) and 15-nearest-neighbor projection onto Fig. 3 reference CD8 cells. OneK1K^4^ and Terekhova^6^ cohorts used single baseline draws per donor.

### Statistics and reproducibility

No statistical method was used to predetermine sample size; all eligible healthy baseline donors and cells meeting quality and minimum cell-count thresholds across the 19 pretraining cohorts and external validation cohorts were included. Investigators were not blinded during computational analyses because all pipelines were deterministic and automated with fixed random seeds. All association analyses treated individual donors as the independent statistical unit under a three-stage hierarchy (within-donor aggregation, within-cohort covariate-adjusted HC3 regression, and DerSimonian–Laird random-effects meta-analysis). Across held-out validation donors, median per-donor compositional correlation between predicted and harmonized reference labels was 0.999. Pre-specified exclusions comprised post-vaccination Day 7 draws in baseline aging analyses and 45 CIMA sub-batch donors whose cells localized to cohort-isolated high-immediate-early-gene neighborhoods (retaining these donors with batch covariates left conclusions unchanged), as well as test-set donors (n = 92) held out from all downstream analyses. Two-sided *P* values were adjusted for multiple comparisons within each test family via the Benjamini–Hochberg procedure.

## Ethics statement

This study analyzed exclusively de-identified, publicly available human PBMC datasets from previously published studies (publications and repository accessions in Supplementary Table 1). All original studies received approval from their respective institutional review boards or ethics committees, with written informed consent obtained from all participants or legal guardians as documented in the primary publications.

## Data availability

All 19 pretraining PBMC cohorts are publicly available, with primary references and accession numbers detailed in Supplementary Table 1; Sound Life and its follow-up cohort are available in the Gene Expression Omnibus (GEO) under accession numbers GSE271896 and GSE275067,^1^ and cohorts including AIDA were obtained through CZ CELLxGENE Discover.^51^ External validation and perturbation datasets are available in GEO under accession numbers GSE96583 (IFN-β stimulation),^42^ GSE214546 (trimodal TEA-seq T cells),^36^ GSE119450 (primary T-cell CRISPR knockouts),^16^ and GSE264667 (Jurkat genome-wide CRISPRi),^48^ from the original publication for OneK1K,^4^ on Synapse under accession syn49637038 for the Terekhova cohort,^6^ and from MSigDB for Hallmark gene sets.^33^

## Code availability

Interactive single-gene multi-cohort expression queries and pan-atlas *in silico* perturbation reports (deletion, downregulation, and upregulation across all 23 immune identities) are publicly accessible through the PRIMORA web server at https://primoraatlas.com/. Precomputed PRIMORA representations, 23-identity and 18-program readouts, stable subcluster annotations, naive CD4 T continuum coordinates, and source data for all main and supplementary figures are released with this study.

## Acknowledgements

Computational resources for model inference and device testing were provided by the SHIROKANE supercomputer system at the Human Genome Center, The Institute of Medical Science, The University of Tokyo. Model training and data analyses were performed using the Supermicro ARS-111GL-DNHR-LCC and FUJITSU Server PRIMERGY CX2550 M7 (Miyabi) systems at the Joint Center for Advanced High-Performance Computing (JCAHPC). This work was supported by the Japan Society for the Promotion of Science (JSPS) KAKENHI (grant no. JP26K25585) and the Japan Science and Technology Agency (JST) SPRING program (grant no. JPMJSP2108).

## Author contributions

W.X. and Z.Z. contributed equally to this work. Conceptualization: W.X. Methodology: W.X., Z.Z. and Y.Y. Software: W.X. Formal analysis: W.X. and Z.Z. Investigation: W.X. and Z.Z. Data curation: W.X., Y.Y. and Z.Z. Statistical analysis: W.X., Y.Y. and Z.Z. Web server development: W.X. Writing—original draft: W.X. and Z.Z. Writing—review and editing: W.X., Z.Z., X.Y., Ya.Z., Yi.Z., Y.G., W.G., Y.Y. and K.N. All authors read and approved the final manuscript.

